# PlasTracker: A statistical framework for plasmid-host linkage and copy number inference from metagenomic Hi-C data

**DOI:** 10.64898/2026.12.10.773082

**Authors:** Jonathan Chiu-Chun Chou, Ashley R. Wolf

## Abstract

Horizontal gene transfer is an important evolutionary mechanism for bacteria to acquire new traits, including antimicrobial resistance and virulence factors. Plasmids are the primary vehicles of such transfer, yet our ability to study plasmid-host linkages in complex microbial communities remains limited. Current methods including conjugation assays, reporter-based methods, MGE-FISH, and PCR-based methods are restricted to known plasmid sequences and culturable isolates. Hi-C proximity ligation sequencing enables study of novel plasmid-host pairs through physical linkage of spatially related DNA fragments. However, no computational tool currently exists to extract both qualitative and quantitative information on plasmid-host linkages from Hi-C datasets.

Here we present PlasTracker, a statistical framework developed to quantitatively determine the copy number of plasmids within bacterial hosts based on metagenomic Hi-C data. PlasTracker models Hi-C contact counts as a function of contig length, number of restriction sites, and sequence abundance using a negative binomial distribution. With this statistical model, we calculate the confidence of plasmid-host assignments and the copy number of each plasmid-host linkage. We have tested PlasTracker with simulated Hi-C datasets to assign plasmid-host linkages, demonstrating improved performance over threshold-based methods. Using simulated short-read shotgun sequencing data, PlasTracker calculates the copy number of 75% of plasmid-host pairs within a 2-fold range of the simulated copy number. PlasTracker presents an opportunity to realize the full power of metagenomic Hi-C data to gain a comprehensive understanding of plasmids and their dynamics in complex microbial communities.

## Introduction

Plasmids are mobile genetic elements that can exist and replicate independently from chromosomes. Some plasmids are integrative, capable of inserting themselves into the chromosome, while non-integrative plasmids only exist extrachromosomally. Plasmids can be transferred between bacterial cells by transformation or conjugation. Antibiotic resistance genes (ARG)^1^ and virulence factors^2^ are often mobilized by plasmids and create serious concerns to human health. Assigning plasmids to bacterial hosts within microbial communities is a non-trivial but important problem that will inform the fight against antimicrobial resistant pathogens.

Molecular techniques to characterize plasmid transfer require an understanding of plasmid sequence and are not high-throughput.^3^ Conjugation assays are a gold standard approach where the donor bacteria carrying the plasmid of interest (POI) is co-cultured with the recipient bacteria.^4-9^ Fluorescence-based methods can increase throughput using microscopy or fluorescence activated cell sorting (FACS) of communities^10-13^. Other methods, such as OIL-PCR^14^ and CRISPR-AMRtracker,^15^ can define plasmids-host linkages by relying on known sequences for cloning and designing probes. Many of these techniques require prior knowledge of plasmid sequences or culturable hosts, limiting their use in complex communities.

Metagenomic Hi-C sequencing^16-20^ is powerful because it is culture-independent, high throughput, and requires no prior knowledge of plasmid sequence or plasmid host assignment. Proximity ligation allows DNA within the same cells to form ligated DNA that becomes physical evidence of co-localization, which is necessary to correctly assign plasmids to their bacterial hosts. Hi-C sequencing was originally developed to capture chromatin structure, and applying Hi-C sequencing to metagenomic samples has yielded greater resolution in binning and localization of extrachromosomal genetic elements.^16,17,21-25^ Computational tools for analyzing metagenomic Hi-C sequencing focus on improving this binning, without focusing on quantitative readouts.

Hi-C-based binning tools need to differentiate true ligation signals from background spurious signals. Hi-C contact read counts are biased by the number of restriction sites, contig length, and contig coverage. Current tools control for these biases using either a normalization based or statistical model based approach, but in general do not try to classify plasmids. Bin3C^26^ normalizes contact counts by the product of restriction site counts for both contigs, followed by bistochastic matrix balancing. MetaTOR divides by the geometric mean of the two contigs’ coverages.^27^ HiCBin,^28^ MetaCC,^29^ and ImputeCC^30^ utilize regression models to systematically remove bias. HiCBin relies on HiCzin,^31^ which is based on a zero-inflated negative binomial regression model. However, HiCzin estimates bias parameters from contig pairs with taxonomic annotation, requiring prior species assignment.^31^ MetaCC improves upon HiCBin by summing Hi-C contacts mapping to one contig to eliminate the reliance on species assignment and the zero-inflated model.^29^ However, MetaCC and the other described tools do not consider whether contigs are plasmid or chromosomal DNA.

Several Hi-C analysis tools do assign MGE-host linkages. ProxiMeta^16^ normalizes the Hi-C contacts with contig coverages and utilizes a Markov Chain Monte Carlo (MCMC)-based algorithm to bin the contigs. ProxiMeta defines the presence/absence of linkages with arbitrary Hi-C read thresholds. ViralCC constructs a virus-host interaction graph from Hi-C contacts for viral MAG binning but reports only qualitative linkages.^32^ Most recently, METAHICT identifies MGE-host candidate pairs from normalized Hi-C contact matrices using an empirical Z-score threshold.^33^ Other publications identifying plasmid-host relationships are similarly qualitative, establishing a cutoff to assign linkages based on raw Hi-C contact counts or abundance-normalized Hi-C contacts.^17,23,34-38^ However, arbitrary cutoffs are unable to reliably differentiate between technical noise and true biological signal, and none of these approaches report per-host plasmid copy number. There is a need for a more sophisticated statistical approach to accurately assign plasmid-host linkages with confidence metrics and compute copy numbers of specific plasmids within a given host.

Here we present PlasTracker, a statistical framework that enables plasmid-host linkage assignments and copy number inference from metagenomic Hi-C datasets. PlasTracker generates contact maps for contigs in order to infer copy numbers for each plasmid-host pair using a negative binomial regression model. We then infer copy number and determine that it is significantly above the noise level. The confidence intervals of the parameters and copy numbers are estimated by bootstrapping. PlasTracker outperforms arbitrary cutoff methods for sensitivity and specificity of plasmid-host assignment on a simulated model community. For copy number inference, 75% of the copy number estimates are within two-fold difference of the ground truth. PlasTracker is the first open-source tool to provide statistically supported plasmid-host assignments with quantitative per-host copy number inference and confidence metrics.

## Methods

### Creation of simulated dataset

Reference genomes of ten selected human gut bacteria were downloaded from NCBI (**Table S1**). *Bacteroides cellulosilyticus, Bacteroides thetaiotaomicron, and Eggerthella lenta* each contain plasmids within the NCBI reference genomes. These plasmids are termed p529 (*E. lenta*, 3.8 kb), pBcel (*B. cellulosilyticus*, 2.8 kb), pMMCAT (*B. cellulosilyticus*, 98 kb), and p_Bt (*B. thetaiotaomicron*, 33 kb). Six communities were designed to distribute the four plasmids amongst the ten bacteria with various copy numbers (0.1 to 20) and host ranges (**Table S2**).

Hi-C reads were generated with Sim3C^39^ in Hi-C mode using the profile option. MluCI and Sau3AI were selected to be the two restriction enzymes to match the common choices in metagenomic Hi-C. The initial dataset was simulated to 20 million ligated read pairs and no shotgun-like read pairs were included to represent the effective Hi-C sequencing depth. The published Sim3C simulation pipeline was modified to allow for variable abundance in the community file and to better simulate multi-plasmid hosts.

Paired shotgun metagenomic reads were generated with InSilicoSeq^40^ using an abundance profile (--abundance_file). Abundance profiles were created based on the community profiles by calculating the relative abundance (abundance of cell × copy number × length) of each fasta sequence and normalizing the sum to one. 50 million read pairs were simulated with the HiSeq error model.

Since contigs for Hi-C mapping may be generated from pooled samples, we generated a separate set of 160 million shotgun reads in order to build fragmented contigs and simulate dataset pooling. The four plasmids constituted 0.01% to 0.58% of the shotgun reads which ensured enough coverages to assemble plasmid contigs. This set of simulated reads were assembled with MEGAHIT^41^ with default k mers and contig length cutoff of 1000 bp. The assembled contigs were mapped back to reference genomes using BWA-MEM^42^ and the contigs assigned to same reference genome were binned to a MAG. The contigs mapped to plasmids were kept as individual contigs for the PlasTracker pipeline. For datasets without reference genomes, we plan to use a plasmid-classifying tool at this stage to define chromosomal versus plasmid contigs.

The Hi-C reads for each simulated sample were aligned to the assembled contigs by BWA-MEM with the -5SP parameter. The shotgun reads were aligned to the contigs by BWA-MEM with default parameters. The Hi-C dataset was subsampled to 10M, 5M, 2M, 1M, 500K, and 200K read pairs. The shotgun dataset was subsampled to 20M, 10M, 5M, 2M, and 1M read pairs. Each subsampling was performed five independent times.

### Contact map generation in PlasTracker

MAGs, contigs, and alignment files were input for generating contact map files. Contact maps report the number of Hi-C reads supporting a contact between two contigs. Unpaired reads, secondary alignments, supplementary alignments, and poor alignments (mapq < 30 or matchLength < 30) were discarded. Shotgun read alignment files were used to calculate the reads mapped per kilobase (RPK) for each contig. Furthermore, the contigs binned to the same MAG were used to calculate the abundance (RPK) of the MAG. Our python script calculates the contig length and the number of restriction sites for each contig. This information was used within PlasTracker for the statistical model below.

### Statistical modeling in PlasTracker

Let *H* be the contact counts between contig *i* and contig *j*, where *i* ≠ *j. H*_*ij*_ is modeled with negative binomial distribution.

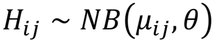

*µ*_*ij*_ is biased by the length of the contig *l*_*i*_, the number of restriction sites *s*_*i*_ and the abundance of the contig *a*_*i*_. Therefore, they can be linked by linear-logarithmic equations.

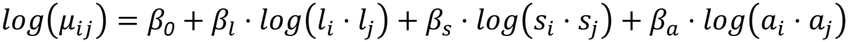

To further remove noise on abundance quantification, the abundance of the contigs is assumed to be the same within the same MAG. Therefore, the abundance of a contig is represented by the abundance of the corresponding MAG, where the bin abundance is the length-weighted average of the contig abundances.

Overall, all contig pairs fall into one of the two scenarios:

1. intra-MAG pairs, where both contig *i* and *j* are in MAG *k*.

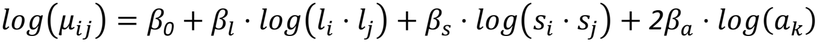
2. plasmid-MAG pairs, where contig *i* is in MAG *k* and contig *p* is annotated as plasmid. The abundance of plasmid contigs can be expressed as the multiplication of copy number *c*_*p*_ and the abundance of the bin *a*_*k*_.

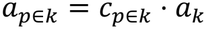

therefore,

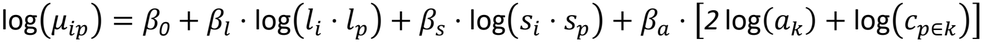

Overall, the final model becomes

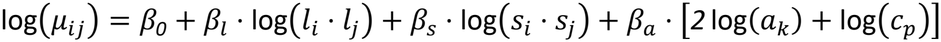

where the intra-MAG pairs *c*_*p*_ is fixed to 1.

Furthermore, the abundance of the plasmid from shotgun reads pose as a constraint for the copy numbers.

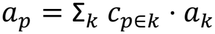

From the contact map, each element is extracted out as (*H*_*ij*_, *l*_*i*_, *l*_*j*_, *s*_*i*_, *s*_*j*_, *a*_*k*_) . (*β*_*0*_, *β*_*l*_, *β*_*s*_, *β*_*a*_, *θ, c*_*p*∈*k*_}), which are the parameters and copy numbers for all plasmid-MAG pairs, are all fitted at once. Plasmid-MAG pairs that do not observe any contacts (*H*_*ip*_ = *0*) are omitted from copy number fitting.

### Significance test for plasmid-host linkages in PlasTracker

To assign plasmid-host linkages, a statistical test was performed. The null hypothesis is that the copy number for the linkage is not different from the noise level (default is a copy number of 0.05). To calculate the p value, plug-in likelihood ratio test is employed. Briefly, the likelihood of the primary fitted result is calculated. For each plasmid-MAG pair that has a fitted copy number larger than the noise parameter, the copy number is set to the noise level, and the likelihood is calculated again with all other parameters fixed. The significance test is performed with the following statistics.

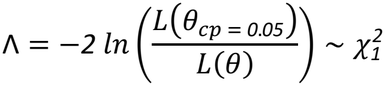

For non-zero plasmid-MAG pairs with a fitted copy number less than the noise, the p value is directly set at 1. P values were corrected by the Benjamini-Hochberg procedure with user-defined false discovery rate (default 0.05), applied independently to all plasmid-MAG pairs within each sample.

### Non-parametric bootstrapping for confidence intervals

Confidence intervals were estimated non-parametrically through bootstrapping at the MAG level. At each bootstrap step, the MAGs included in the PlasTracker pipeline are resampled with replacement. Then, the data entries associated with the bootstrapped MAG list are assembled to become the dataset for fitting. To avoid dataset inflation, which may happen by sampling large MAGs more, the total number of entries is down sampled to the same number of entries as the original dataset. After bootstrapping is done, the 2.5^th^, 25^th^, 50^th^, 75^th^, and 97.5^th^ percentiles as well as standard deviation are reported.

### Assessment of PlasTracker Performance on simulated dataset

The performance of PlasTracker was evaluated for two tasks: qualitative host assignment and quantitative copy number inference. PlasTracker tests each contig-MAG pair independently and assigns an individual copy number estimate. For plasmids assembled into multiple contigs, a plasmid-MAG linkage is called if at least one contig-MAG pair achieves a significant q-value. Copy number estimates are reported at the contig level. Sensitivity is the proportion of true plasmid-host pairs, defined by the ground truth, that are correctly predicted by the method. Specificity is the proportion of non-existent plasmid-host pairs, defined by the ground truth, that are correctly rejected by the method. In comparison, we also tested the performance of raw contact count threshold and normalized contact threshold (contacts normalized by the abundance of its bacterial host). For copy number inference, accuracy was assessed using the root mean square error (RMSE) where the error is defined as the *log*_*2*_(*inferred copy number/ground truth copy number*). Depth dependency analyses were performed by assessing the above metrics with the independently subsampled Hi-C and shotgun datasets. While varying the depth of Hi-C reads, the shotgun reads were fixed at 50M reads. While varying the depth of shotgun reads, the Hi-C reads were fixed at 20M reads.

## Results

### PlasTracker, a statistical framework for plasmid characterization in metagenomes

PlasTracker is a statistical framework that aims to extract both qualitative and quantitative information from metagenomic Hi-C sequencing datasets (**Fig. 1**). PlasTracker takes both Hi-C and shotgun alignment files, as well as assembled contigs and binned MAGs, as inputs. In preprocessing, plasmid contigs need to be separated from chromosomal contigs and do not go through the binning process, ensuring all plasmid Hi-C signals are utilized to infer bacterial hosts. If plasmid contigs are binned into MAGs, assignment of plasmids to multiple hosts will be missed.

**Figure 1.**
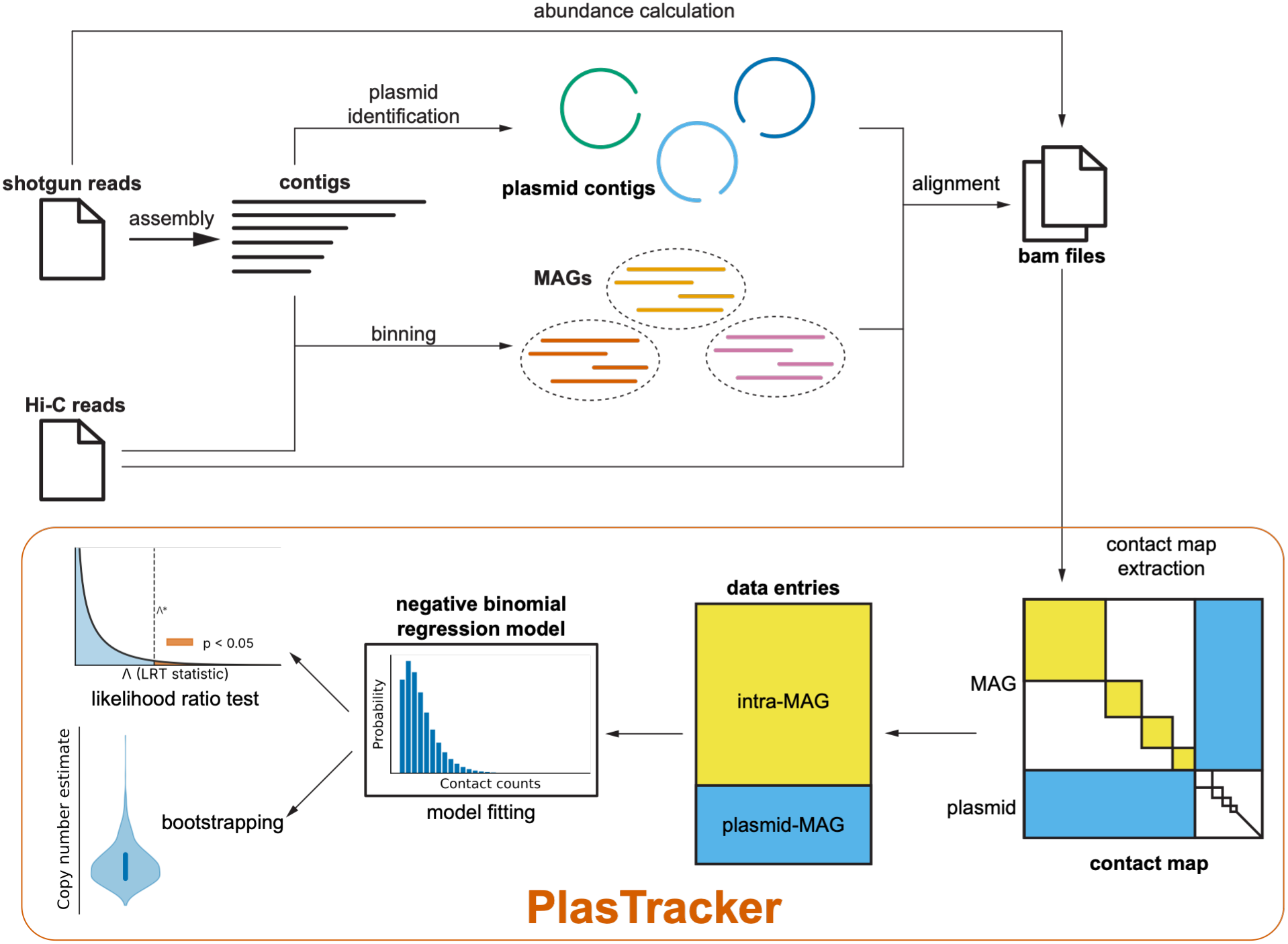
Schematic of PlasTracker workflow. In pre-processing, the shotgun reads are assembled into contigs. The contigs are separated into plasmid contigs and chromosomal contigs. The chromosomal contigs are binned with Hi-C-based or shotgun-based binning tools (see Methods). The Hi-C and shotgun reads are aligned to the plasmids and MAGs. Enclosed in the orange box is the PlasTracker framework. First, a contact map is constructed. The Hi-C contacts along with the features are extracted from the contact map. The data entries are then fitted with a negative binomial regression model. Based on the primary fitting result, likelihood ratio tests and bootstrapping are performed to obtain the confidence intervals and significance of the plasmid-host linkages.

PlasTracker infers host assignments and copy numbers in four steps. First, PlasTracker constructs a contact map with the given alignment files. Each contig is also labeled with MAG or plasmid assignment, contig length, number of restriction sites, and the abundance from the shotgun alignments. Data entries are extracted from the contact map and fitted with a negative binomial regression model (See Methods). To test the significance of each plasmid-host assignment, plug-in likelihood ratio tests are performed. Confidence intervals of the inferred copy numbers are generated by bootstrapping.

### Tool validation with simulated dataset

We simulated six communities (C1-6) with ten common gut bacteria and four plasmids (**Table S1, S2**). The ground truth copy numbers are set from 0.2 to 20. A plasmid is distributed to at most four bacterial hosts. C1-3 limit a maximum of one plasmid per host, while C4-6 allow a host to carry more than one plasmid. C4-6 allows investigation on whether the co-existence of plasmids would diminish PlasTracker performance. First, we tested the performance of host assignments in comparison to threshold-based methods. The comparison was performed across a range of thresholds to generate precision-recall curves (PRC, **Fig. 2A**) and receiver-operating curves (ROC, **Fig. S1**). In both cases, PlasTracker outperforms threshold-based methods across a range of sensitivities. In the PlasTracker PRC, the precision drastically improves across sensitivities. While PlasTracker exhibits near-perfect sensitivity, false positives still exist. This potentially originates from technical limitations of Hi-C sequencing that are modeled by the simulation data, such as spurious contacts and misalignment to phylogenetically similar bacteria. The performance is relatively stable across individual communities (**Table 1, S3**).

**Table 1.**
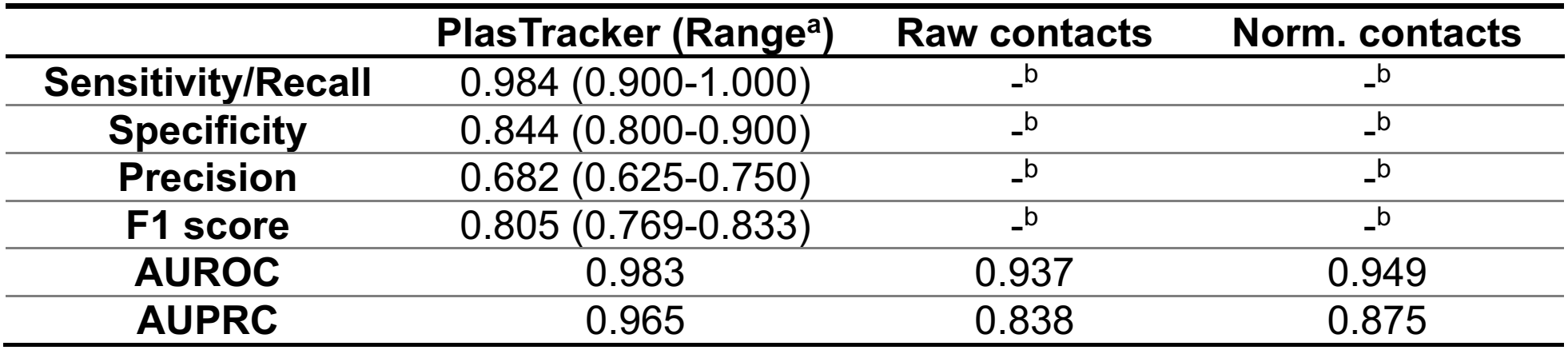
Performance of PlasTracker and threshold-based methods for plasmid-host linkage assignment. ^a^Range is reported as the performance range of the six individual communities. ^b^Operating point metrics are not reported for threshold-based methods as there is no principled threshold selection criterion.

**Figure 2.**
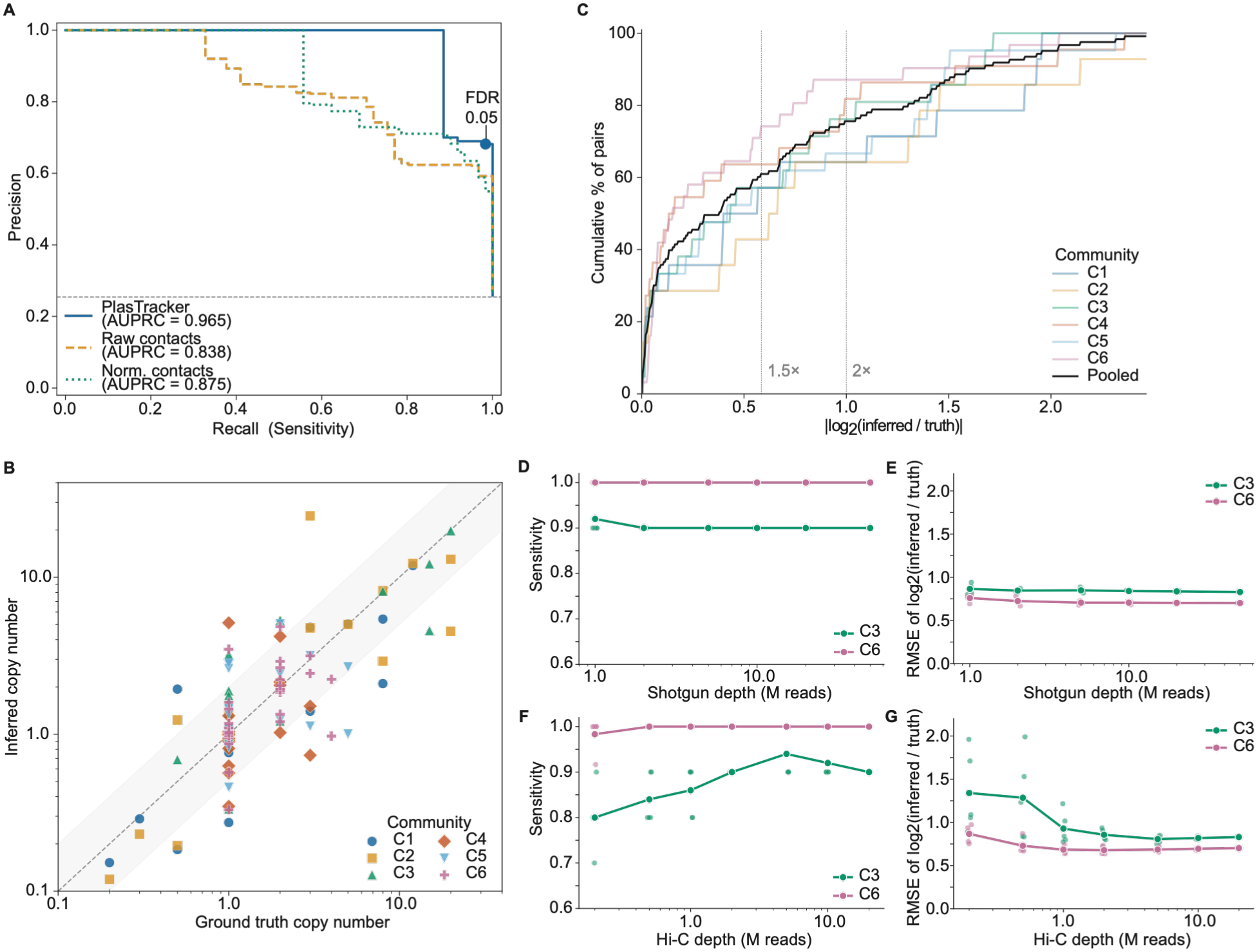
(**A**) Precision-recall curve of PlasTracker and threshold-based methods for plasmid-host linkage assignment. Blue line depicts the result from PlasTracker with the blue dot plotting the performance at the default false discovery rate of 0.05. Orange dashed line and green dotted line depict the assignment with raw and normalized count thresholds, respectively. The gray line indicates the PRC of a random classifier on the simulated dataset where the proportion of ground truth plasmid-host pairs is 0.254. (**B**) Scatter plot of the ground truth copy numbers and the inferred copy numbers from PlasTracker. The gray diagonal dashed line is where the two perfectly match each other. The shaded gray area is where the inferred copy number is within 2-fold difference of ground truth. (**C**) Cumulative distribution of |log_2_(inferred/truth)| for individual communities and the pooled dataset. The two vertical lines indicate 1.5-fold and 2-fold differences between the inferred and ground truth copy numbers. (**D**-**G**) Sensitivity (**D, F**) and RMSE of |log_2_(inferred/truth)| (**E, G**) as a function of shotgun sequencing depth (**D, E**) and Hi-C sequencing depth (**F, G**), assessed on communities C3 and C6 representing contrasting levels of difficulty. For Hi-C depth analysis, shotgun reads were fixed at 50 million read pairs. For shotgun depth analysis, Hi-C reads were fixed at 20 million read pairs.

We then tested the accuracy of copy number inference. The inferred copy number follows the trend of ground truth (**Fig. 2B**). There is no observed systematic error based on community identity. We also examined if the error correlates with specific characteristics including number of restriction enzyme sites, contig length, host abundance or copy number (**Fig. S2, S3**). Copy number does not correlate with the signed error (Pearson’s r -0.223) or the absolute error (Pearson’s r 0.120) (**Fig. S2D, S3D**). The most correlated feature with the signed error is the number of restriction sites (Pearson’s r = 0.564) and contig length (r= 0.512) (**Fig. S2A, B**). For absolute error, host abundance exhibits a Pearson’s r of -0.339 (**Fig. S3C**). Overall, 60% of the inferences are within 1.5-fold difference of the ground truth, and 75% of the inference are within 2-fold (**Fig. 2C**).

A depth dependency analysis (**Fig. 2D-G**) was performed to ensure the robustness of the tool as well as define the effective Hi-C sequencing depth required to accurately infer copy numbers. We subsampled the original dataset to compare the performance of host assignment and copy number inference at different sequencing depths. We selected C3 and C6 to perform this analysis as they are the most complex communities and likely require the most sequencing depth. Neither the sensitivity of plasmid-host assignment nor the RMSE of the copy number calculation are affected by the shotgun sequencing depth of a given sample (**Fig. 2D, E**). However, this analysis does not take into account the overall sequencing depth required from pooled samples to generate useful contigs in the case of no reference genomes. Hi-C sequencing depth does impact these metrics for community C3 when the effective falls below 1 million read pairs (**Fig. 2F, G**). The effect is less strong for C6. The variability of performance also increases when the effective Hi-C sequencing depth drops. Specificity was also examined, but no significant trend was observed within the tested range (**Fig. S4**). PlasTracker performance is more correlated with the depth of Hi-C sequencing than shotgun sequencing. In a ten-member community with four plasmids, 1 million read pairs is sufficient to maximize PlasTracker performance.

With the simulated communities described here (10 MAGs, 4 plasmids, ∼32,000 contig pairs, 100 bootstrap replicates), a runtime of 180–220 seconds was observed on 24 CPU threads. The primary model fit converges in about 30 seconds. The majority of runtime is consumed by bootstrap resampling, which scales linearly with number of bootstraps. For larger communities with hundreds of MAGs and thousands of plasmid contigs, runtime is expected to increase with the number of contig pairs and bootstrap replicates but remain feasible for typical dataset sizes.

## Discussion

PlasTracker is the first open-source tool to perform plasmid characterization on metagenomic Hi-C datasets with per-host copy number estimation and formal statistical inference. Prior to PlasTracker, ProxiMeta^16^ and METAHICT^33^ are the only platforms that provide plasmid-host linkage; however, these methods remain qualitative in their data analysis.^25,34^ PlasTracker utilizes a similar negative binomial regression model to HiCzin^31^ and NormCC,^29^ expanding on this framework to enable plasmid characterization and plasmid copy number determination on a per species basis. To do this, Plastracker fixes the copy number of intra-MAG contig pairs at 1, and freely estimates copy number for plasmid-MAG pairs. The pipeline calculates absolute copy number from shot gun sequencing coverage while Hi-C contacts inform the relative distribution across candidate hosts. PlasTracker regresses Hi-C contacts by contig length, number of restriction sites, and abundance, similarly to NormCC.

Our approach has some limitations due to the technical challenges of our question. To assign plasmid-host linkages with statistical confidence, PlasTracker employs a likelihood ratio test against the null hypothesis to test that copy number does not exceed the noise floor (default at copy number of 0.05). The test uses a plug-in rather than profile likelihood, with nuisance parameters held at their full-model estimates during null evaluation. The resulting p-values may be modestly anticonservative, though the strong empirical performance observed in simulation (AUPRC = 0.965) suggests this approximation has limited impact in practice. Because pairs with fitted copy number below the noise floor are assigned p = 1, the test is effectively one-sided. P-values are corrected for multiple comparisons using the Benjamini-Hochberg procedure, applied independently within each community. Contig pairs sharing a contig or MAG are not fully independent observations, and genomic distance, a known predictor for Hi-C contacts is not modeled, similar to prior approaches. These dependencies may contribute to anticonservative p-values and will be addressed in future work.

For plasmid-host assignment, PlasTracker exhibits a sensitivity of 0.984 and precision of 0.682. This represents a strong improvement in limiting false positives compared to threshold-based methods. The preparation of Hi-C libraries can also introduce false positives due to the ligation process. Ligation is processed in a diluted sample where the ligated ends are expected to be far from all the other ends except the ones that are fixed together. However, there is non-zero probability that spurious contacts are formed and become sources of false positives.^31^ Alignment is also a potential source for false positives given the existence of closely-related species in the microbiome.^28^ With flexible noise cutoff and FDR parameters, users can make the assignment more stringent if desired. We found a noise cutoff of 0.05 and FDR of 0.05 to be a good starting point for plasmid analyses in metagenomic data.

We observed that a threshold of one million Hi-C reads was sufficient to plateau PlasTracker performance. However, this is for a simulated ten-member community. It is expected that more reads will be needed for more complicated communities, such as gut and environmental microbiomes. It should be noted that the Hi-C sequencing depth mentioned here is only the ligated reads. In Hi-C library preparation, the enrichment is imperfect and shotgun-like reads can account for 50% to 80% of all reads.^35,43^ Given that gut and environmental microbiomes typically contain hundreds of MAGs, and assuming linear scaling with community complexity and a Hi-C ligation efficiency of 20–50% (i.e., 50–80% of reads are shotgun-like), we estimate that approximately 40–100 million total Hi-C read pairs are needed for reliable quantitative information in a community of ∼200 MAGs. As a practical minimum, we recommend at least 20 million total read pairs for communities of up to 50 MAGs.

PlasTracker was developed to define plasmid dynamics in real-world microbial communities. With the inferred copy number, metagenome-wide plasmid characterization and tracking of horizontal gene transfer across time is possible. Hi-C sequencing has always provided evidence of plasmid-host linkages. However without appropriate tools, we were just scratching the surface when it comes to generating biological insight from this data. PlasTracker can provide new findings from existing datasets as well as enable the design of new studies to uncover plasmid biology.

## Code Availability

PlasTracker is available on GitHub: https://github.com/AWolfLab/PlasTracker

## Acknowledgements

This research was supported by NIH grants R35 GM147512 and R21 AI202293 to ARW. The authors thank Elizabeth Purdom and Mark Young for helpful statistical discussions. Claude (Anthropic) was used in the editing of human generated text and in the development of analysis code. All code was reviewed and validated by the authors. All scientific interpretations and conclusions are the authors’ own. The authors take full responsibility for the integrity and accuracy of the work.

