## Supplemental Materials for "PlasTracker: A statistical framework for plasmid-host linkage and copy number inference from metagenomic Hi-C data"

**Table S1.** Ten bacteria used in simulated dataset

| Bacteria | Abbreviation | Phylum | NCBI accession |
| --- | --- | --- | --- |
| *Bacteroides cellulosilyticus* | Bc | Bacteroidota | GCF_018292125.1 |
| *Bacteroides thetaiotaomicron* | Bt | Bacteroidota | GCF_014131755.1 |
| *Parabacteroides merdae* | Pm | Bacteroidota | GCF_025151215.1 |
| *Enterocloster bolteae* | Eb | Bacillota | GCF_000371705.1 |
| *Roseburia intestinalis* | Ri | Bacillota | GCF_900537995.1 |
| *Ruminococcus gauvreauii* | Rg | Bacillota | GCF_025151995.1 |
| *Eubacterium callanderi* | Ec | Bacillota | GCF_000152245.2 |
| *Bifidobacterium pseudocatenulatum* | Bp | Actinomycetota | GCF_001025215.1 |
| *Eggerthella lenta* | El | Actinomycetota | GCF_021378605.1 |
| *Desulfovibrio piger* | Dp | Pseudomonadota | GCF_951793255.1 |

**Table S2.** Plasmid assignments in individual communities

| | p529 (3.8kb) | pBcel (2.8kb) | pMMCAT (98kb) | p_Bt (33kb) |
| --- | --- | --- | --- | --- |
| C1 | **El(1)**, Pm(0.2), Rg(5) | **Bc(1)**, Ec(12), Bp(0.3) | none | **Bt(1)**, Eb(8), Ri(0.5), Dp(3) |
| C2 | **El(1)**, Bt(0.2), Rg(12) | **Bc(1)**, Bp(5), Ec(0.3) | none | Eb(20), Pm(8), Ri(3), Dp(0.5) |
| C3 | **El(1)**, Ri(0.5), Eb(20), Dp(0.2) | **Bc(1)**, Pm(8) | Bp(1) | **Bt(1)**, Ec(15), Rg(2) |
| C4 | **El(1)**, Bc(2), Eb(1) | **Bc(1)**, Bt(2) | **Bc(1)** | **Bt(1)**, Eb(3), Ri(1), Dp(2) |
| C5 | **El(2)**, Bt(1), Ri(1) | **Bc(1)** | El(1) | Eb(5), Bc(3), Dp(2), Pm(1) |
| C6 | **El(1)**, Bt(3), Eb(2), Ri(1) | **Bc(1)**, Eb(3), Dp(1) | **Bc(1)**, Bt(2) | **Bt(1)**, Eb(4), Dp(2) |

**Table S3.** Performance metrics for individual communities

| | n_pos | n_neg | TP | FP | FN | TN | Sens. | Spec. | Prec. | F1 |
| --- | --- | --- | --- | --- | --- | --- | --- | --- | --- | --- |
| C1 | 10 | 30 | 10 | 4 | 0 | 26 | 1.000 | 0.867 | 0.714 | 0.833 |
| C2 | 10 | 30 | 10 | 5 | 0 | 25 | 1.000 | 0.833 | 0.667 | 0.800 |
| C3 | 10 | 30 | 9 | 3 | 1 | 27 | 0.900 | 0.900 | 0.750 | 0.818 |
| C4 | 10 | 30 | 10 | 6 | 0 | 24 | 1.000 | 0.800 | 0.625 | 0.769 |
| C5 | 9 | 31 | 9 | 5 | 0 | 26 | 1.000 | 0.839 | 0.643 | 0.783 |
| C6 | 12 | 28 | 12 | 5 | 0 | 23 | 1.000 | 0.821 | 0.706 | 0.828 |
| Pooled | 61 | 179 | 60 | 28 | 1 | 151 | 0.984 | 0.844 | 0.682 | 0.805 |

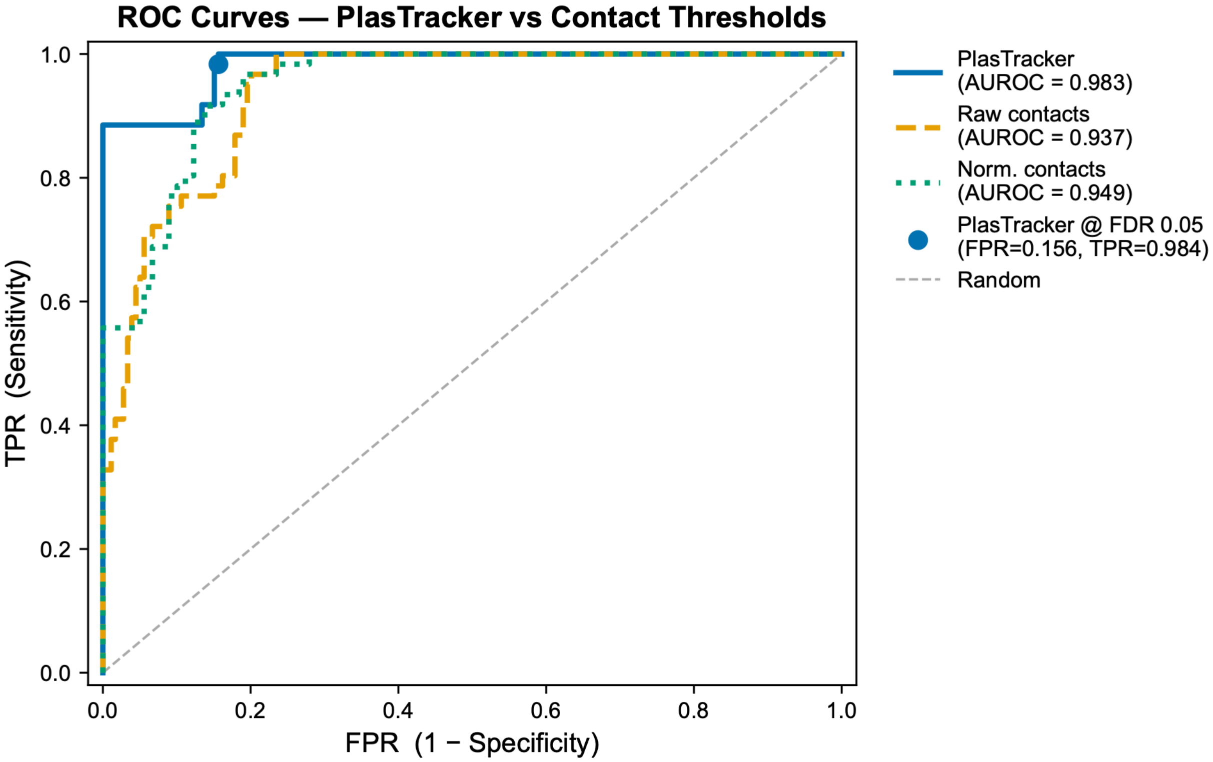



**Figure S1.** Receiver-operating curve (ROC) of PlasTracker and threshold-based methods for plasmid-host linkage assignment. Blue line depicts the result from PlasTracker with the blue dot plotting the performance at the default false discovery rate of 0.05. Orange dashed line and green dotted line depict the assignment with raw and normalized count thresholds, respectively. The gray line indicates the ROC of a random classifier.

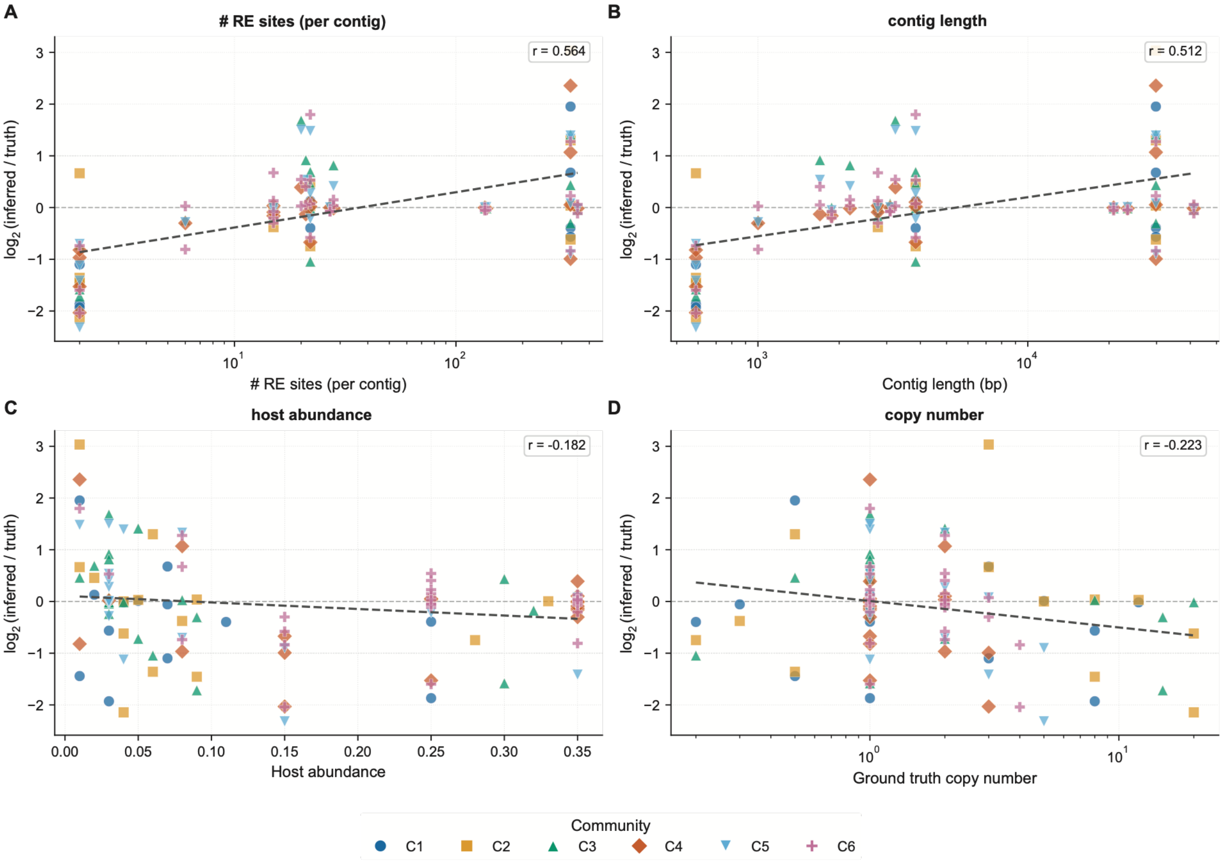


**Figure S2.** Scatter plot of $\log_2$(inferred/truth) against number of restriction site (**A**), contig length (**B**), host abundance (**C**), and copy number (**D**). The dashed line indicates the regression equation for each linear regression. Pearson’s r value is labeled on each panel.

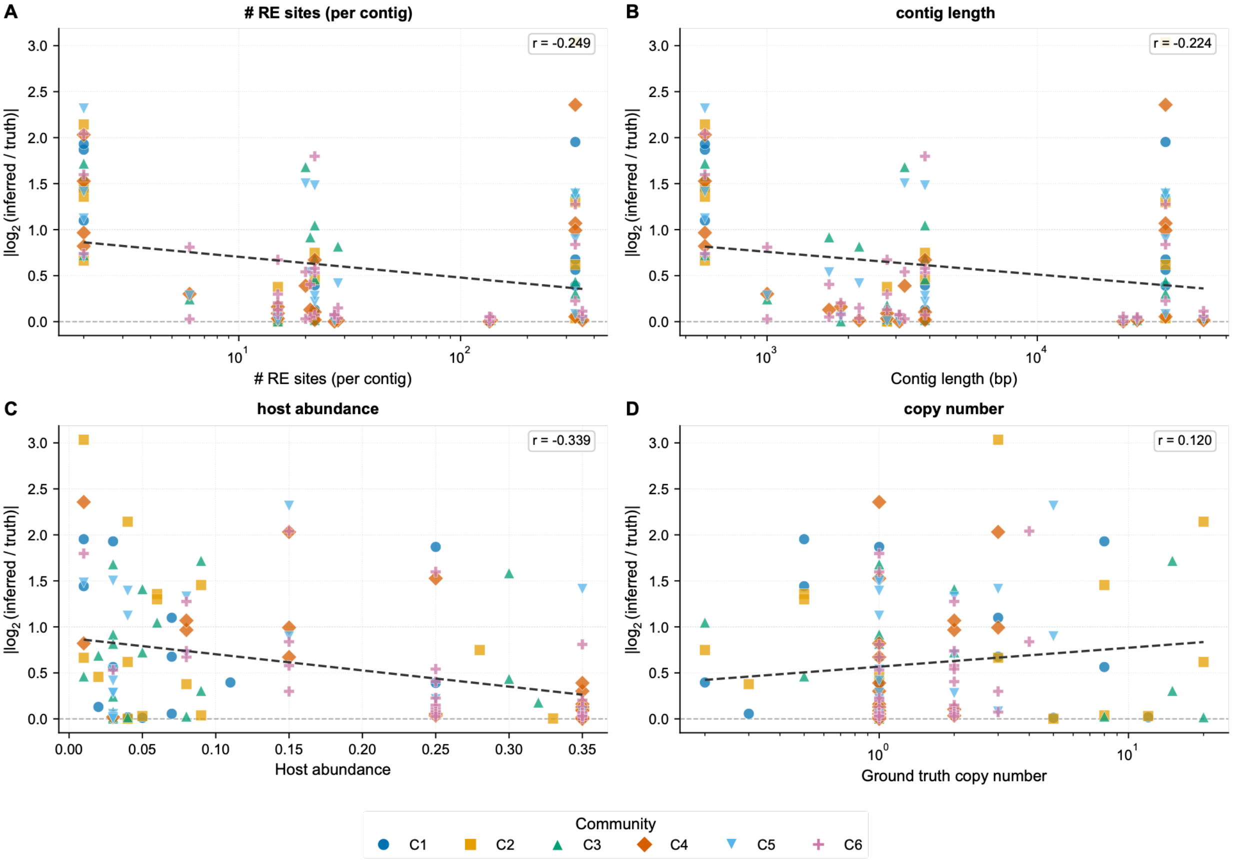



**Figure S3.** Scatter plot of absolute value of $\log_2(\text{inferred/truth})$ against number of restriction site (**A**), contig length (**B**), host abundance (**C**), and copy number (**D**). The dashed line indicates the regression equation for each linear regression. Pearson’s r value is labeled on each panel.

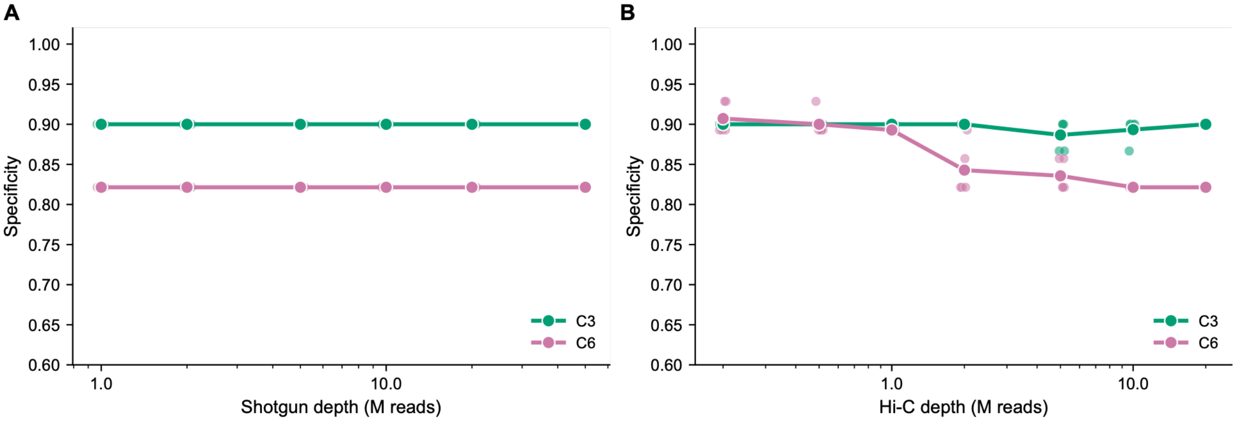


**Figure S4.** Sensitivity as a function of shotgun sequencing depth (**A**) and Hi-C sequencing depth (**B**), assessed on communities C3 and C6 representing contrasting levels of difficulty. For Hi-C depth analysis, shotgun reads were fixed at 50 million read pairs. For shotgun depth analysis, Hi-C reads were fixed at 20 million read pairs.
